# Evaluating color vision deficiency (CVD) inclusiveness in scientific graphs and diagrams through a matrix-based simulator and Random Forest model

**DOI:** 10.64898/2026.12.01.770623

**Authors:** Can Luo, Gordon Stein, Michael R King

## Abstract

Color vision deficiency (CVD) is a condition impacting millions of people worldwide. However, due to their inherent complexity, scientific figures and diagrams that use multiple colors to distinguish elements are in many cases not accessible to people with limited color vision. Hence, we have developed a quantitative method to assess the inclusiveness of scientific figures for people with CVD. A matrix-based CVD simulator and a Random Forest model are applied to accurately identify CVD-confusing figures. The Random Forest model achieves 82.4% accuracy in the test dataset when compared against human annotation. Applying this method, we found that 72.6% of figures from a sample of papers from ACS Bioengineering and Biotechnology are likely confusing to readers with CVD, along with 66.3% for Annals of Biomedical Engineering and 62.4% for npj Regenerative Medicine.

## Introduction

Color vision deficiency (CVD), also commonly referred to as “color blindness”, impacts millions worldwide, with prevalence varying by population, especially by sex [1]. In some regions, over 8% of males have reduced color vision [9], but reduced prevalence in other populations may only cause reduced awareness of the issue. In order to foster a more inclusive culture in the sciences, it is paramount that the published scientific literature is made accessible to as wide an audience as possible, including people with CVD. While it is difficult to provide equivalent accessibility for figures to readers with complete blindness, accessibility for CVD often only requires the selection of a color palette with limited confusion between colors when viewed with reduced ability to distinguish between them [2]. Without awareness of how their work appears to readers with CVD, authors often create figures which range from easily misread to useless when viewed without full color information. In addition to the benefit for readers, scientific authors should prefer CVD-accessible figures for their own self-interest during the peer review process; with multiple reviewers the probability at least one has CVD is substantial [3]. While many color maps and palettes have been created to be CVD-friendly, scientists have not been quick to adopt them [4]. Furthermore, many journals provide instruction for other readability or accessibility related topics, such as [11], to ensure reliable presentation of data, without noting the potential for the figures to become unintentionally misleading to a subset of the audience when their appearance to individuals with CVD is ignored. Data presented in scientific work must be both accurate and accessible wherever possible, and there is a clear opportunity for technology to have a key role in helping make this possible.

While red-green color blindness is the most common form of CVD by a significant margin [5], there are a multitude of variations within CVD, as it includes any impairment in an individual’s ability to differentiate between different hues. These variations consist of different phenotypes of cone cells in the retina. The expression, or lack of expression, of the gene encoding the opsin proteins used by cone cells to detect light, can result in a type of cone functioning normally, anomalously, or not at all. Each of the three types of cone cells typically found in the human eye is activated by a different region of the visual spectrum, approximating red, green, and blue. However, the responsivity spectra of the red and green cones (also referred to as L and M cones as an abbreviation for “long” and “medium” wavelengths, respectively) overlap almost entirely while the spectrum of the blue cone (also referred to as the S cone for “short” wavelength) does not have as significant an overlap with the other two cones. This causes similar difficulties distinguishing reds and greens with limited function of either the M or L cones. The different types of CVD are named depending on which cone is anomalous and the severity of its anomaly. The prefix “prota-” is used to denote variations affecting the L cone, “deuta-” for the M cone, and “trita-” for the S cone, with the suffix “-anomaly” indicating partial function and “-nopia” indicating no function. For example, protanopia refers to an absence of function in the L cones.

This work focuses on accessibility for individuals with protanopia for multiple reasons. While protanomaly and deuteranomaly are more common forms of CVD, individuals with those conditions have much less difficulty distinguishing between colors compared to protanopia. Additionally, protanopia and deuteranopia have similar changes to color vision, ideally making the output of a preliminary work focusing on protanopia also applicable to deuteranopia.

Hereby, we introduce our program, Horus, a color vision deficiency (specific to protanopia) inclusiveness classification tool. It is a combination of a CVD simulator (using a matrix specific to protanopia) and a Random Forest model trained on a real dataset of scientific figures annotated by a domain expert. Horus is shown to have high accuracy in the task of differentiating CVD-confusing and CVD-accessible images. It achieved 88.4% F1 score on the training set and 82.4% F1 score on the test set. We then applied Horus to 460 images randomly collected from three journals to assess their CVD inclusiveness, revealing a notable pattern of limited CVD accessibility in current publications: 66.7% of the investigated images would not be readable to CVD individuals. Therefore, it is necessary to put more effort into making scientific figures more accessible to people with CVD.

A version of this tool, along with its source code is available at the following GitHub repository: https://github.com/volcano1998/Horus

## Related Work

Researchers have previously noted a lack of CVD accessibility in figures and attempted to find solutions to the problem. [6–8] Previous studies evaluating prevalance of CVD inaccessable figures in publications have found it to be one of many issues limiting the readability of scientific graphics [10]. Especially damaging to CVD readers’ ability to clearly interpret diagrams have been the colormaps and palettes used to create figures. Many software packages default to, or simply make available, colormaps with potentially confusing colors, with a worst case of mappings creating a range from red to green [2, 4]. Improving the color mappings used in figures may also provide improved readability for people without CVD [12]. Our work presents a novel tool for evaluating the CVD accessibility of figures in scientific publications. This work also presents additional statistics of the continuing issue of CVD accessibility in such publications.

Some existing work has focused on methods to improve accessibility automatically. For example, Jang et al demonstrate a system using color profiles to help make figures more accessible to people with CVD [13], but this was only applied to the Ishihara test plates as evaluation. The R package scatterHatch [14] was created to improve CVD accessibility in scatter plots, to fill in the lost color information with texture. Some journals attempted to improve accessibility by banning the use of red-green color maps, but the alternatives they mandate may cause some other limitations in readability [15], and some readers have instead requested to have multiple color palettes available for each figure [16]. While our work does not provide a new system to automatically create CVD accessible figures, it could be used to help determine where such techniques would be necessary, as these techniques are not appropriate for all figure types.

## Results

### Model performance

We manually annotated 148 pairs of original and CVD-simulated images from Annals of Biomedical Engineering. If the CVD-simulated image lost a significant amount of information from color contrast compared to the original image, then the image pair was labeled as confusing, otherwise the pair is labeled as not confusing. A segment of the annotation table is shown in Figure 5.

After a series of pre-processing, for every image in the annotation table, the 6 features were extracted: minimum key color distance shrinkage factor, mean key color distance shrinkage factor, weighted mean key color distance shrinkage factor, difference of luminance histogram, difference of edges, difference of RGB color by pixel. We split the annotation table into two parts: training data (containing 119 images), test data (containing 29 images). We adopt the power of Random Forest to learn the feature difference between CVD-confusing and CVD-accessible images. The training performance and test performance are presented in Figure 1 and Table 1.

**Table 1.** Model performance on training set and test set.

|  | **Training performance** | **Test performance** |
|---|---|---|
| **TP** | 57 | 14 |
| **FN** | 7 | 2 |
| **FP** | 8 | 4 |
| **TN** | 47 | 9 |
| **Recall** | 0.89 | 0.88 |
| **Precision** | 0.88 | 0.78 |
| **F1** | 0.88 | 0.82 |

**Fig 1.**
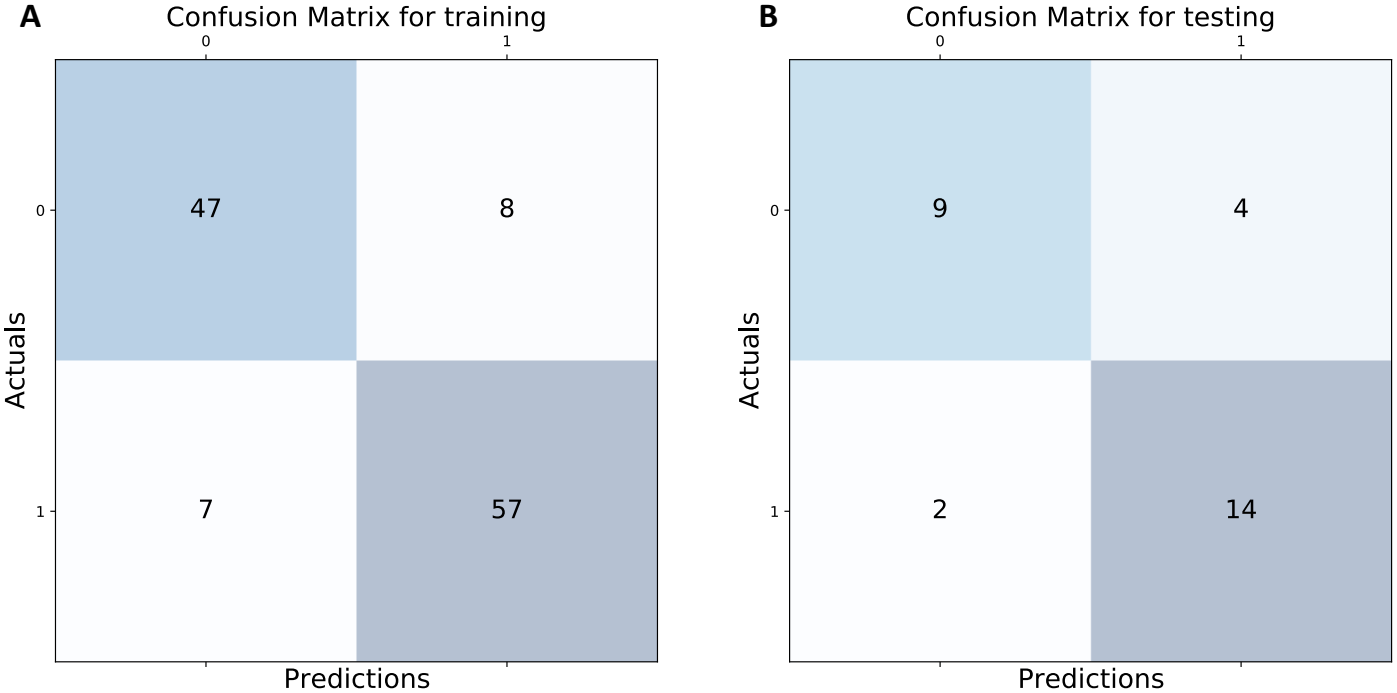
Confusion matrix for training set and test set. 1 encodes confusing, 0 encodes accessible in prediction column.

In Figure 1A, it is evident that our model achieves excellent accuracy in the training set. It correctly identified 57 images that are labeled as confusing with only 7 false negatives(Recall = 89%). 8 images were misclassified as CVD-confusing while they are labeled as non-confusing in manual annotations (False discovery rate = 12%). Figure 1B corresponds to the performance on the test set, where our model correctly identified 14 out of 18 images that are labeled as confusing (Recall = 88%), and misclassified 4 images as CVD-confusing while they are labeled as non-confusing in manual annotations (False discovery rate = 22%).

The numeric metric is summarized in Table 2. For the training data, our model achieved great accuracy (recall = 0.89, precision = 0.88 and F1 = 0.88). For the test data, our model still demonstrated high accuracy ( recall = 0.88, precision = 0.78, F1 = 0.82). Therefore, our model successfully learned the difference between CVD-confusing and accessible images and it can be generalized to larger datasets.

**Table 2.** Image CVD inclusiveness prediction across different journals.

| **Journal** | **Total** | **Non-confusing** | **Confusing** | **Confusing percentage** |
|---|---|---|---|---|
| **npj Regenerative Medicine** | 210 | 79 | 131 | 62.4% |
| **Annals of Biomedical Engineering** | 86 | 29 | 57 | 66.3% |
| **ACS Bioengineering and Biotechnology** | 164 | 45 | 119 | 72.6% |

To confirm the performance of this model with a set of images determined to be either CVD-confusing or accessible by an outside source, it was used to predict CVD-confusion on the Ishihara test plates, commonly used as a simple diagnostic for CVD [20]. Each of the 38 plates (with the exception of two “control” plates) contains an image made up of a group of circles of varying hues, designed such that a number or pattern is visible without CVD, but with CVD will disappear or appear to be different. As an example, a pair of “vanishing” (the symbol is not visible with CVD) Ishihara plates and a CVD-simulated versions of them are shown in Figure 2, with the numerals becoming invisible in Figures 2B and 2D. While some of the plates are designed to be readable only to a viewer with CVD, the colors required for this effect would result in an image predicted as confusing. The two control plates were excluded. Of the 36 plates designed to be confusing, all 36 were predicted as confusing.

**Fig 2.**
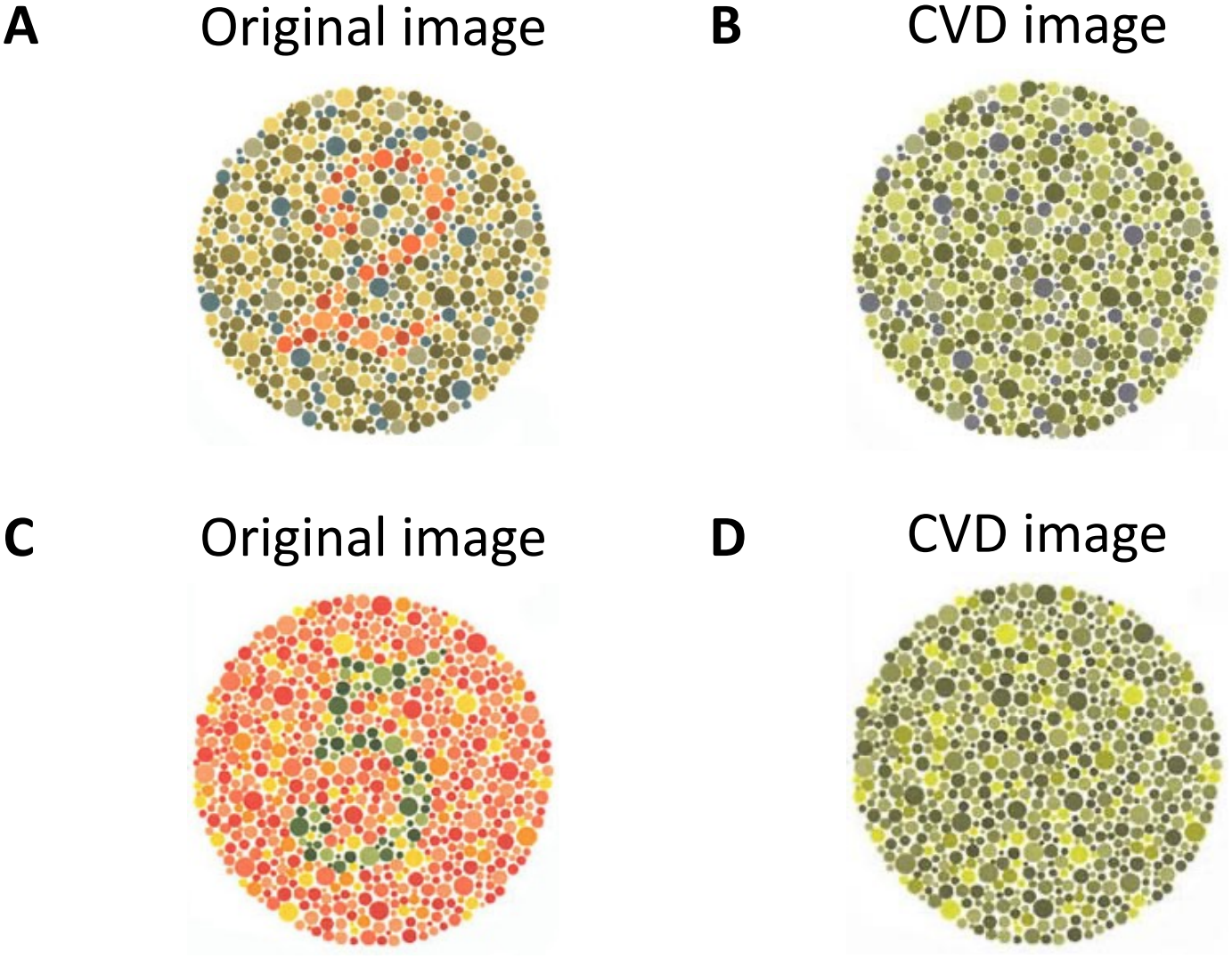
Example Ishihara plates. A and C are unmodified images. B and D are CVD-simulated versions of A and C, respectively.

### CVD inclusiveness in different journals

We downloaded 210 figures from npj Regenerative Medicine, 86 figures from Annals of Biomedical Engineering, 164 figures from ACS Bioengineering and Biotechnology. We performed the same feature extraction procedure to these figures and applied the pre-trained model to predict the figures’ inclusiveness. npj Regenerative Medicine was predicted to have 131 CVD-confusing images out of 210 and the percentage of CVD-confusing was 62.4%. Annals of Biomedical Engineering was predicted to have 57 CVD-confusing images out of 86 and the percentage of CVD-confusing was 66.3%. ACS Bioengineering and Biotechnology was predicted to have 119 CVD-confusing images out of 164 and the percentage of CVD-confusing was 72.6%. In conclusion, every journal published a significant number of figures that are not accessible to readers with CVD.

We also present some representative prediction results from our model prediction. Figure 3A shows three example images that remain easy to interpret after applying the CVD simulation. Notably, P3 uses a gradient of color composed of 3 tones, but it still conveys the correct information after CVD simulation, which illustrates the importance of choosing the right color palette. Conversely, in Figure 3B, P5 also uses a gradient color palette, however, its information becomes significantly distorted after CVD simulation because it utilizes both green and red colors within the same image. From Figure 3, we can note that our model faithfully classifies images in terms of CVD-inclusiveness, which implies that our model has the potential to become a powerful automatic CVD inclusiveness evaluation tool for various institutes and researchers.

**Fig 3.**
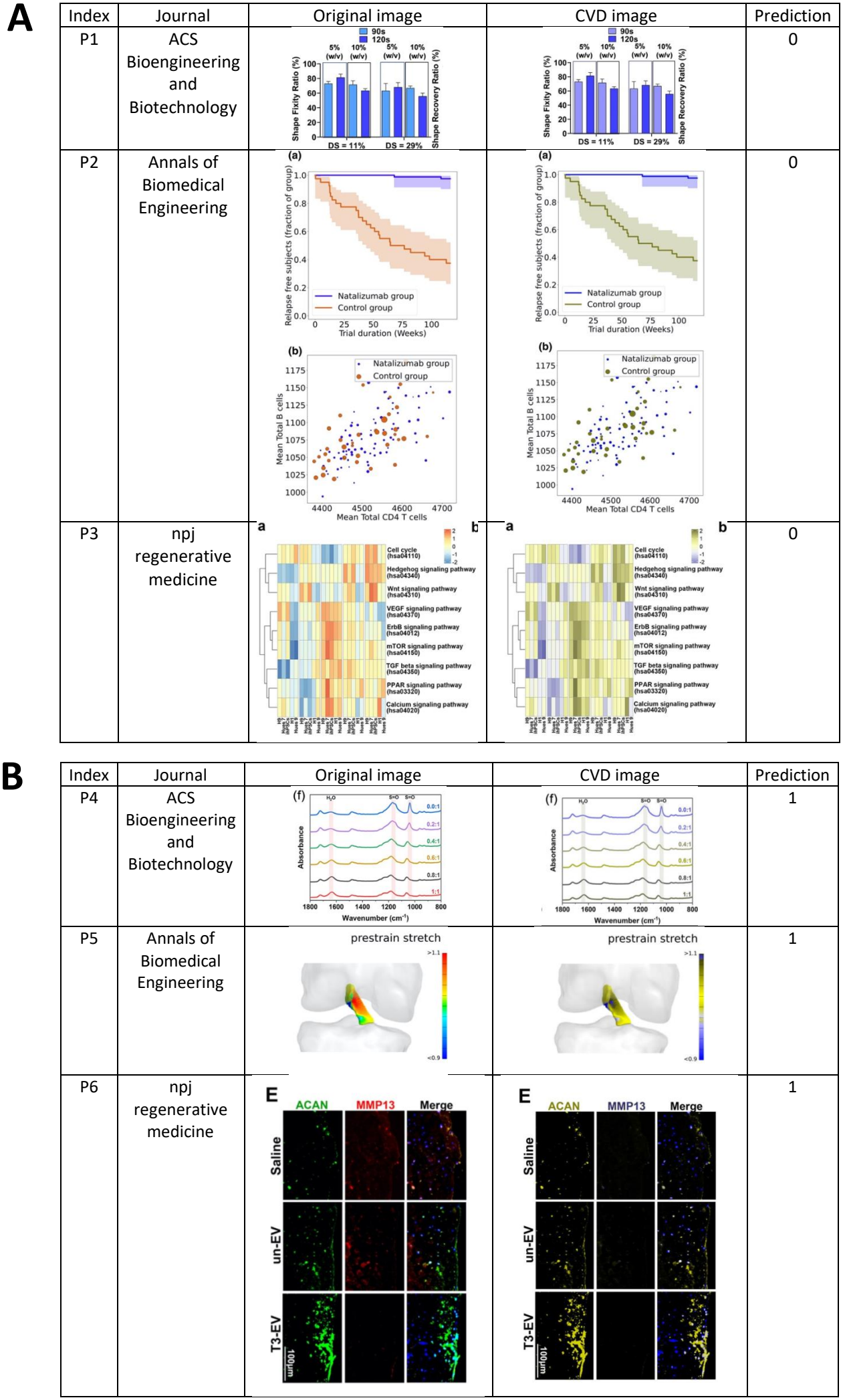
Prediction example. A. Images that are predicted to be accessible to people with CVD. B. Images that are predicted to be confusing to people with CVD. 1 encodes confusing, 0 encodes accessible in prediction column.

## Discussion

In this project, we developed a tool, Horus, to accurately identify CVD-confusing images, specifically targeting figures found in scientific publications. By comparing the model’s predictions to manual annotations, our model shows great performance (F1 = 0.82). This tool could also be applied to a broader background: automatic pre-publication checks for journals, self-checks for individual researchers, or it could potentially be embedded into peer-review platforms such as Editorial Manager. The demonstrated prevalence of CVD-confusing figures implies a lack of awareness of or interest in accessibility, which could be remedied by mandating an automated check during submission. This tool has the potential to improve inclusiveness in scientific publications for people with CVD.

In addition, by predicting the CVD confusion of figures from three different journals, it is revealed that a significant problem of CVD accessibility exists in current publications. The journal that shows the highest inclusiveness still has 62.4% of figures not likely to be readable for the CVD population. Overall, 307(66.7%) out of 460 investigated figures were unlikely to be accessible to the CVD population.

Several approaches could be used to help mitigate the problem. For example, diagrams can be created using color-blind safe palettes, avoiding using more than 3 colors in same figure, or using line types and scatter shapes to help distinguish elements in graphs.

One limitation of the current tool is that the annotation dataset used only included 148 data points (119 data points as training data, 29 data points as test data). To improve this model, one could include more annotated data with annotations from a more diverse group of experts to improve the generalizability of the model. This expanded dataset could additionally be used to contribute to an expanded meta-analysis evaluating the accessibility of graphics used not only across separate journals, but also evaluating how this has changed over time to determine the overall trend.

An additional limitation of the tool is that it is not capable of understanding the content or context of a figure. Images predicted to be CVD-confusing may only have lost aesthetic color information, becoming less pretty, but not less informative. It is unlikely that a tool operating solely on images as input would be able to determine when this is the case, but language models with multimodal input may be a potential avenue for a system with sufficient understanding of both how the content changed and what the context is to determine the outcome with greater certainty.

## Materials and methods

The method consists of three major parts: feature extraction, model construction, and model prediction.

### Feature extraction

To quantify the CVD-inclusiveness of scientific figures, two kinds of features are extracted: (1) cluster-based feature (key color distance shrinkage factor) (2) pixel-based features (difference of luminance histogram, difference of edges and pixel-by-pixel difference).

### Cluster-based feature

1. k-means clustering: For cluster-based feature extraction, the image is first converted into the RGB color space. Then k-means clustering is applied to extract key colors in the image. After k-means, the center of each cluster is regarded as the key colors in the image. A value of 7 is used for k in this experiment.
2. Apply CVD filter to key colors: In our analysis, we start by simulating protanopia because it is one of the most prevalent CVD subcategories. In future applications, this model can be generalized to additional subcategories of CVD. To convert the key colors into the protanopia versions, we use the following formula from Schmitz [17]:

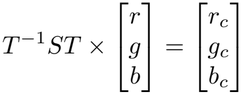

T is given as below:

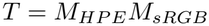

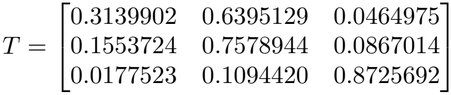

S is given as below:

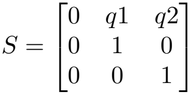

*T* is the transformation matrix for converting colors from RGB to LMS space, while *S* is a transformation applying a simulation of protanopia. As people with protanopia are missing the L cone, *S*_1,1_ = 0. q1 and q2 are solved under the constraint that the colors white and blue need must be maintained after applying the transformation. As a result, q1 = 1.05118294, q2 = -0.05116099.
3. Calculate pair-wise distance shrinkage: The next step calculates the pairwise distance of 21 pairs out of 7 key colors using Euclidean distance for before and after the CVD simulating transformation is applied (Figure 4). The distance is calculated as

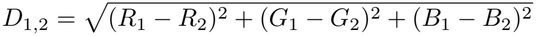

The distance shrinkage is defined as

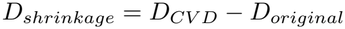

As a result, every image is associated with 21 shrinkage factors. Later, we use the minimum, the average, and the weighted average of 21 shrinkage factors as the input features for model training.

**Fig 4.**
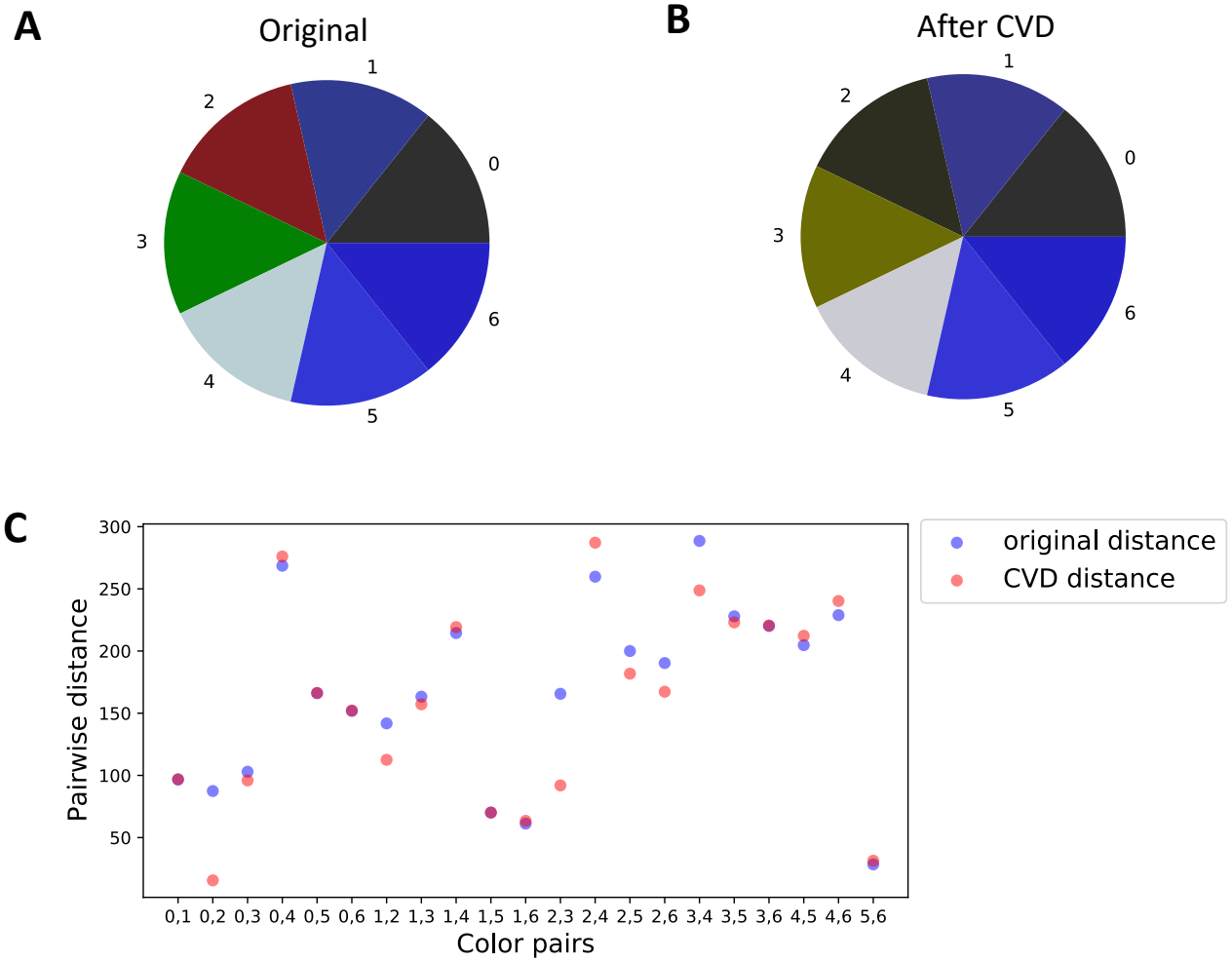
A demonstration of key color distance shrinkage. A. key color of the original image from k-means. B. key color of the CVD image from k-means. C. key color pairwise distance shrinkage

**Fig 5.**
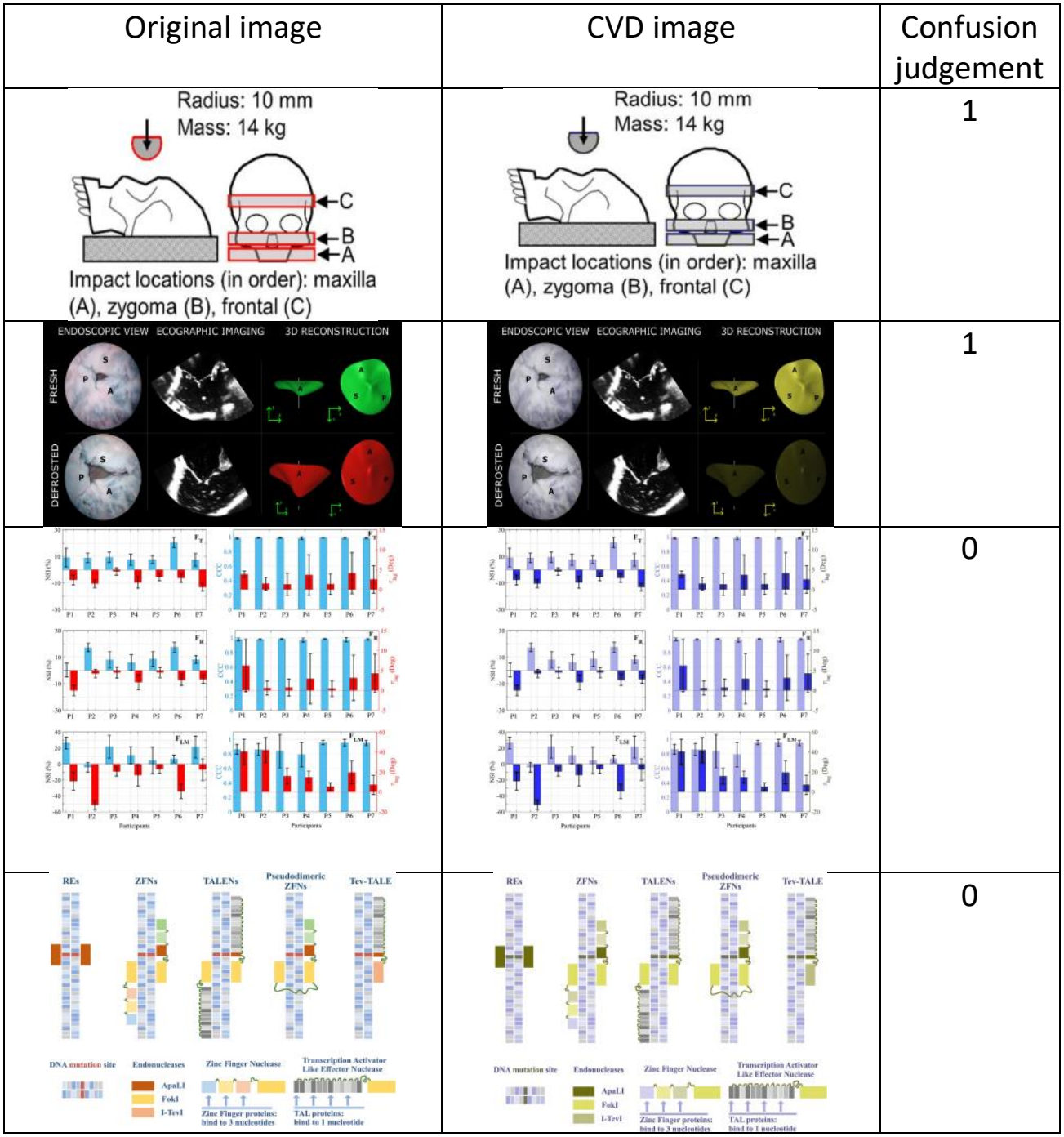
Manual annotation table. In confusion judgement, 1 means this figure is confusing to people with CVD and 0 means this figure is not confusing to people with CVD.

#### Pixel-based features

For pixel-based features, we mainly follow the definition from Kalamaras et al [18] and adjust the formula according to our goal.

In the pixel-based method, we first convert the whole image into CVD version, then calculate any defined features. The features we focus on are difference of luminance histogram, difference of edges, and pixel-by-pixel difference:

- Difference of luminance histogram: We first transform the image from RGB to LUV space and draw a histogram of only the luminance(L) channel. The number of bins is set to 64. The histogram values are normalized so that they sum to 1. Let *h*_*I*_ be the histogram values of the original image, and *h*_*Im*_ be the values of CVD image. The histogram difference is calculated as the Euclidean distance between *H*_*I*_ and *H*_*Im*_.

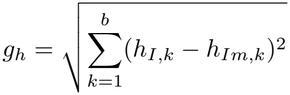
- Difference of edges: The Sobel edge detection operator is used to detect edges in images. If we define A as the source image, and Gx and Gy are two images which at each point contain the derivative horizontally and vertically (equivalent to the edge we aim to detect), the transformation is as below:

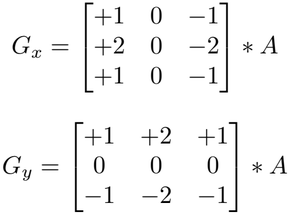

where * encodes the two dimensional convolution operation. Combing *G*_*x*_ and *G*_*y*_

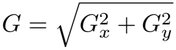

G is an approximate measure of existence of edge in each pixel. The number of edge in an image can be estimated as

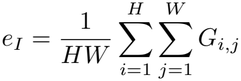

where H and W are height and width of the image. Then, the edge difference can be calculated as :

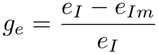
- Pixel-by-pixel difference: This metric is a simple average pixel-wise Euclidean distance in RGB space.

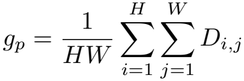

where

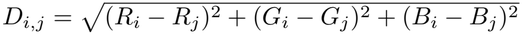

Specifically, to control the noise introduced from CVD simulation, distances smaller than a threshold set to 0.01 were not included when calculating the average distance.

## Model construction

### Manual annotation

All Open Access articles from npj for 2022

Images were extracted from the provided PDF files of these publications for annotation.

However, not all images included in the published PDF files are relevant to this work. For example, journal logos, publication dates added as images instead of text, and author biography headshots should be excluded. Figures without color are also irrelevant, as they will not appear differently to a reader with CVD. The majority of these categories are possible for the software to detect and ignore automatically. As most journals have standards requiring a minimum resolution for figures, a minimum size constraint of 75 pixels in each dimension eliminates the majority of irrelevant images added as part of the publication process. A minimum saturation constraint removes images without any significant color content. Additionally, a handful of images were removed manually to improve the quality of the training dataset. An attempt was made to remove images where the color provides no meaningful information. Under this rule, figures including, but not limited to, multiple-categorical line plots, bar plots, fluorescence images, and complex heatmaps would be retained, while pictures of experiment animals or equipment used for illustrative purposes, along with simple flowcharts, etc., would be excluded.

Each figure selected for annotation was then annotated by a pair of domain experts comparing the original and CVD-simulated images side-by-side. If both annotators agreed on the CVD-accessibility of the figure, it would be included in the final training dataset. In the case where the annotators did not have a consensus, the image was not included.

### Model training

The manual annotation table was then randomly split into a training set (119 image pairs) and test set (the remaining 29 image pairs). A random forest model (max split = 2) from the scikit-learn Python package [19] was trained. The feature used for training the model were: key color distance shrinkage factors (minimum, mean, and weighted mean), difference of luminance histogram, difference of edges, and pixel-wise difference of RGB color. After training completed, the performance on was measured on both training and test sets. The numerical performance metrics are presented in the Results section.

After model performance statistics were gathered, the model was retrained on the entire dataset (148 records) to improve accuracy in prediction.

## Model prediction

We collected 210 images from npj Regenerative Medicine, 86 images from Annals of Biomedical Engineering, and 164 images from ACS Bioengineering and Biotechnology. The feature extraction procedure was applied to all images, and the model created was used to predict if the images were color-blind safe. The outcome of this prediction is shown in the Results section.

